# Dynamic re-tuning of visual feature selectivity along the mouse retinocollicular pathway

**DOI:** 10.64898/2026.12.15.774336

**Authors:** Firdaouss Zemmouri, Santiago Rompani, Hiroki Asari

## Abstract

Visual feature selectivity is shaped first by retinal circuits, but how it changes during transmission to the superior colliculus (SC) remains unclear. Using simultaneous dual-color two-photon calcium imaging of retinal ganglion cell (RGC) boutons and SC neurons in awake mice, we examined direction and orientation selectivity across stimulus spatial frequencies. Increasing spatial frequency shifted both populations from direction toward orientation selectivity, with individual boutons and neurons undergoing substantial changes in their tuning preferences. These transitions involved two distinct response modulations—suppression of preferred-direction responses and enhancement of null-direction responses—whose relative prevalence differed between retinal inputs and collicular outputs. Furthermore, spatial correspondence in tuning preferences between RGC boutons and SC neurons was stronger and extended over longer distances for orientation than for direction selectivity. Together, these findings reveal dynamic re-tuning of visual feature selectivity along the retinocollicular pathway, and suggest that collicular processing further reshapes stimulus-dependent retinal representations.

## Introduction

Neural circuits transform sensory inputs into output signals that guide behavior. In vision, this transformation begins in the retina, where distinct retinal ganglion cell (RGC) types extract specific visual features—such as contrast, orientation, and motion—and transmit them to central targets in parallel streams (Masland, 2012; Baden et al., 2016). Downstream circuits must then decide which retinal inputs to integrate and which computations to perform de novo (Dhande et al., 2015; Reinhard et al., 2019). Understanding the principles governing this process is essential for linking retinal codes to circuit functions and visual representations at different stages of the visual system.

The superior colliculus (SC) offers an especially powerful model to address this question (Basso et al., 2021; de Malmazet and Tripodi, 2023). In mice, the superficial SC receives direct projections from the retina, and forms local circuits that contribute to stimulus discrimination, sensorimotor integration, and visually evoked innate behaviors (Cang et al., 2018; Heymans et al., 2026). SC neurons are tuned to multiple stimulus features, including motion direction and stimulus orientations (Gale and Murphy, 2014; De Franceschi and Solomon, 2018; Li and Meister, 2023), suggesting that retinal signals are both integrated and transformed within local circuity (Shi et al., 2017). However, presynaptic retinal signals and postsynaptic SC responses have rarely been measured simultaneously (Sibille et al., 2022). As a result, it remains unclear to what extent feature selectivity in the SC is inherited from the retina, transformed by local circuits, or shaped by their interactions. It is also unknown if SC applies common transformations to all retinal inputs or performs feature-specific computations tailored to each input channel.

These questions are particularly important in the context of natural image processing. Behaviorally relevant scenes differ substantially in their spatiotemporal properties, and thus the computations optimal for guiding behavior are likely to vary accordingly (Yu et al., 2018; Skyberg et al., 2022; Dyballa et al., 2026). For example, low spatial frequency (SF) components can provide broad motion cues associated with self-motion or approaching threats, whereas high SF contents highlight local object features, such as edges and contours (Sabbah et al., 2017; Chen et al., 2018). Indeed, previous studies suggest that visual representations in the SC are not static, but dynamically modulated under different visual and behavioral contexts (Krauzlis et al., 2013; De Franceschi and Solomon, 2020; Baruchin et al., 2023).

Using dual-color two-photon calcium imaging in awake, head-fixed mice, here we simultaneously recorded presynaptic RGC boutons and postsynaptic SC neurons while presenting moving grating stimuli in eight different directions at multiple SFs. This approach allowed us to directly compare the tuning properties of retinal input and SC output under identical stimulus conditions, particularly on their direction selectivity (DS) and orientation selectivity (OS). We found that increasing SF shifted visual representations from DS toward OS in both populations, where individual boutons and neurons exhibited substantial re-tuning. These transitions involved distinct response modulations, with null-direction enhancement being more prevalent in retinal inputs while preferred-direction suppression predominating in SC neurons. Furthermore, nearby RGC boutons and SC neurons exhibited more similar tuning preferences than expected by chance, but this spatial correspondence was substantially weaker and more restricted for DS than OS signals. Together, these findings suggest that stimulus-dependent feature selectivity is already present in retinal inputs, but undergoes additional transformation during retinocollicular processing, highlighting the SC as a feature-dependent integrator that dynamically shapes visual representations.

## Results

How is visual information transmitted from the retina to the SC? To directly address this question, we simultaneously monitored calcium dynamics of RGC boutons and neighboring SC neurons in awake head-fixed mice during visual stimulation (**Fig. 1**). A green calcium indicator was expressed in RGC axons via intravitreal injection of recombinant adeno-associated virus (AAV) vectors carrying the hSyn-axon-jGCaMP8f cassette, and a red calcium indicator in SC somata via local injection of AAV::hSyn-NES-jRGECO1a (**Fig. 1a**). Activity from both populations was then recorded simultaneously within the same field of view (∼0.65-by-0.65 mm) through a cranial window over the SC using two-photon microscopy (**Fig. 1b**). In total, we recorded 3,388 visually responsive RGC boutons and 1,012 SC neurons from four animals.

**Figure 1:**
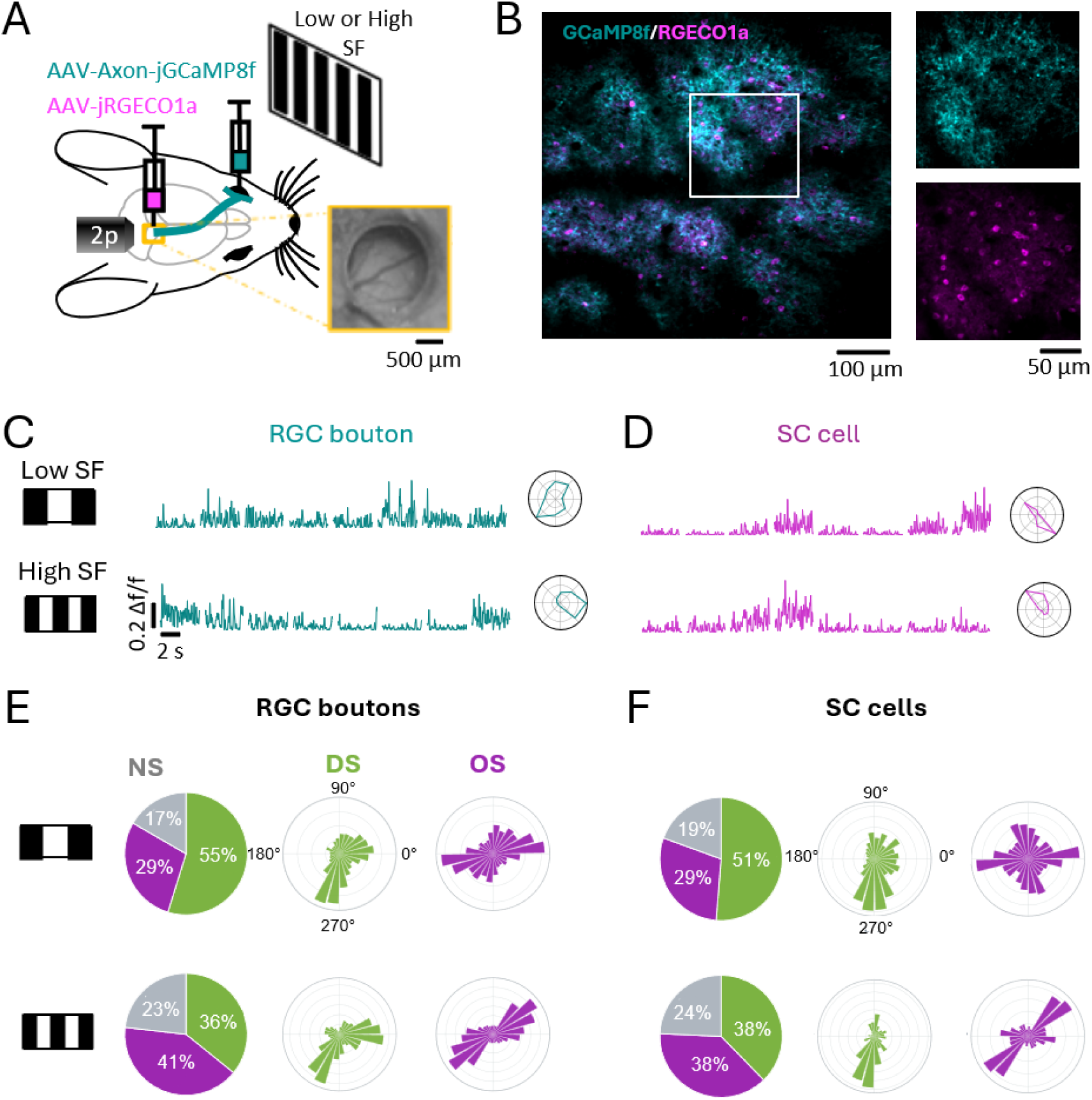
In vivo dual-color two-photon imaging revealed stimulus-dependent re-tuning of direction- and orientation-selectivity in both retinal ganglion cell boutons and local neurons in the mouse superior colliculus. *A*: Schematic diagram of the experimental setup for in vivo dual-color two-photon imaging of the mouse superior colliculus (SC). SC neurons were labelled with a local injection of AAV-jRGECO1a, while retinal ganglion cell (RGC) axons with an intravitreal injection of AAV-axons-jGCaMP8f. Orange square, field of view. *B*: Representative two-photon image frame (left, merged; right, individual channels): cyan, RGC axons labelled with GCaMP8f; magenta, SC somata with jRGECO1a. *C,D*: Trial-average responses of a representative RGC bouton (C) and SC cell (D) to moving grating stimuli in eight different directions, at low (top) and high (bottom) spatial frequencies (SF): left, time series; right, normalized mean responses. *E,F*: Proportion (left) of direction-selective (DS, green), orientation-selective (OS, violet), and non-selective (NS, gray) RGC boutons (E) or SC cells (F), and a polar histogram of their preferred angles (right), measured with low (top) and high (bottom) SF moving grating stimuli.

To assess the OS and DS properties of the recorded RGC boutons and SC neurons, we presented moving grating stimuli across a range of spatiotemporal frequencies (see Methods for details) and classified their response preferences (e.g., **Fig. 1c,d**). Specifically, we quantified the degree of OS and DS using the normalized response vector sum as an index (see Methods for details). Boutons or neurons were then defined as DS if they responded most strongly to a particular motion direction (DS index > 0.12 with p < 0.05); and OS if their responses were tuned to a particular grating orientation regardless of motion direction (OS index > 0.12 with p < 0.05, but not DS).

In both RGC boutons and SC neurons, DS/OS tuning depended strongly on the SF of the visual stimuli (**Fig. 1c-f** and **SFig. 1**). Under low SF stimulation (0.05 cycles per degree; 7.5 or 15°/s), more than a half of the recorded RGC boutons were classified as DS, while less than a third as OS. In contrast, under high SF stimulation (0.32 cycles per degree; 7.5 or 15°/s), only about a third of the RGC boutons were DS, whereas approximately two-fifths were OS (**Fig. 1e** and **SFig. 1a**). Consistent with these shifts in the response preferences, the DS index was significantly higher under low SF than high SF conditions (0.11±0.07 versus 0.09±0.05, median ± median absolute value; p < 0.001, Wilcoxon signed-rank test; **SFig. 1b,c**), whereas the OS index was significantly lower (0.08±0.04 versus 0.12±0.06; p < 0.001; **SFig. 1d,e**). A similar response pattern was observed in SC neurons: more DS cells were identified under low SF conditions (**Fig. 1f**), whereas more OS cells were observed under high SF conditions (**Fig. 1f**). Significant changes in the selectivity indices were, however, observed only for stimulus orientation (low SF, 0.13±0.06; high SF, 0.17±0.08; p<0.001; **SFig. 1i,j**) but not for motion direction (low SF, 0.17±0.09; high SF, 0.16±0.08; p=0.4; **SFig. 1g,h**) at the population level. These results indicate that neural representations of stimulus orientation and motion direction change substantially with stimulus spatial structure at both the retinal input and collicular output levels.

Do these shifts in the response preference reflect small changes across a large population, or large changes within a small number of select cells? To address this question, we examined how the tuning of individual boutons and neurons depended on stimulus properties (**Fig. 2**). We defined a bias index as the difference between the DS and OS indices divided by their sum, and found significant differences between low and high SF conditions in both RGC boutons (0.18±0.33 versus 0.01±0.31; p<0.001, Wilcoxon signed-rank test; **Fig. 2a**) and SC cells (0.13±0.29 versus 0.05±0.28; p<0.001; **Fig. 2c**). Moreover, both RGC boutons and SC cells demonstrated a significant asymmetry between DS-to-OS and OS-to-DS transitions as SF increased (RGC, 9.2% versus 1.9%, p < 0.001, McNemar’s test; SC, 15.7% versus 5.5%, p < 0.001; **Fig. 2b,d**). These results indicate a wide range of re-tuning at the level of individual boutons and neurons, with an overall bias to DS at low SFs and to OS at high SFs, rather than a consistent shift in the DS/OS preference across populations.

**Figure 2:**
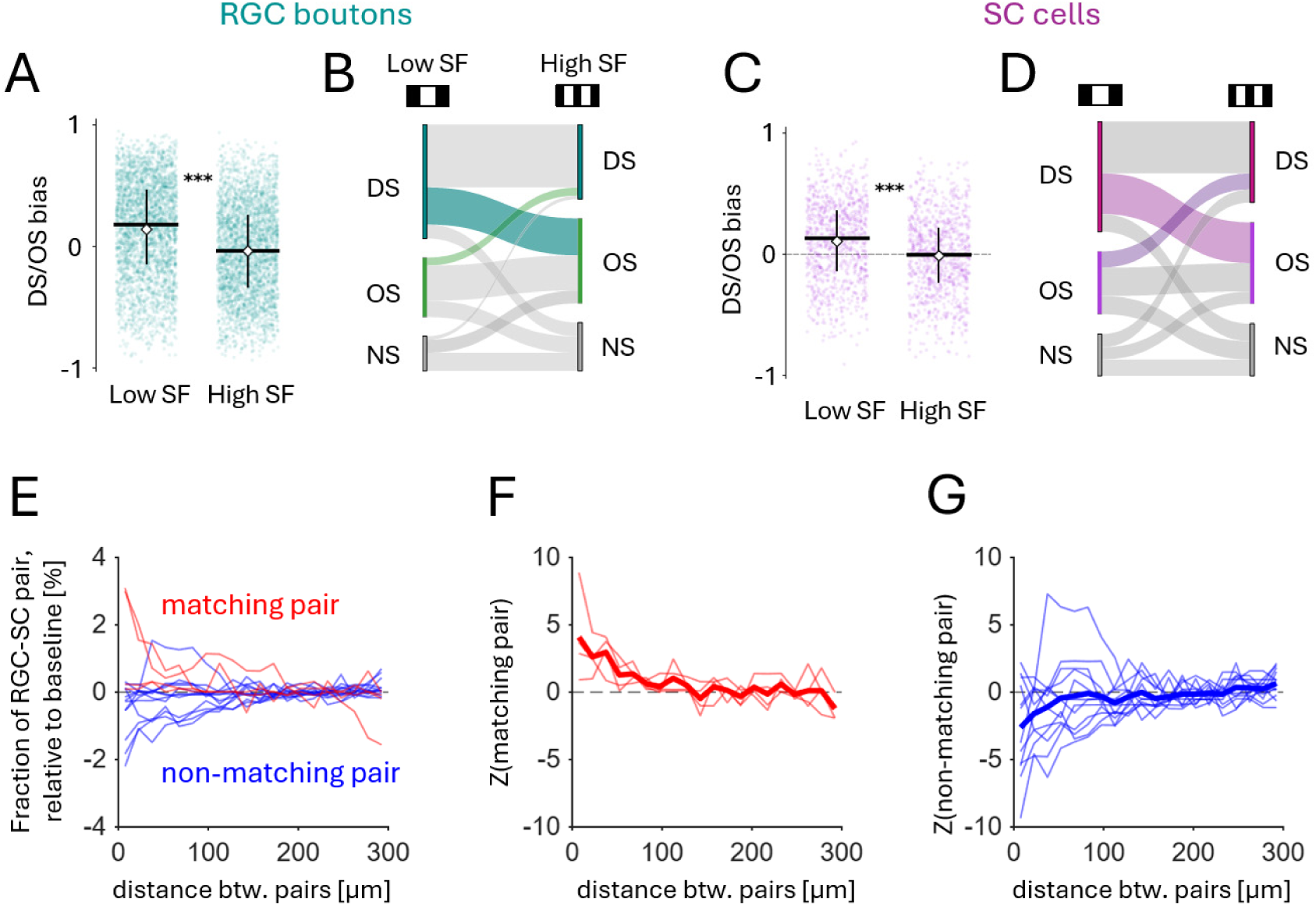
Retinal ganglion cell boutons and superior colliculus cells show stimulus-dependent tuning at the single-bouton/cell level. *A*: Comparison of DS/OS bias of retinal ganglion cell (RGC) boutons, measured with low and high spatial frequency (SF) moving grating stimuli: ***, p<0.001 with Wilcoxon signed-rank test. *B*: Fraction of direction-selective (DS), orientation-selective (OS), or non-selective (NS) RGC boutons, measured with low (left) and high (right) SF moving grating stimuli. Those with DS-OS transition are highlighted in green. *C,D*: Corresponding figure panels for superior colliculus (SC) cells: C, comparison of DS/OS bias; D, fraction of DS, OS, or NS SC cells (violet, those with DS/OS transition). *E*: We classified RGC boutons and SC cells into four categories based on their response selectivity across spatial frequencies (DS-to-OS from low to high SFs, OS-to-DS, no change, and the rest; see also panels B and D), calculated the fraction of RGC bouton - SC cell pairs for each category combination over distance (bin size, 15 µm; red, matching pairs; blue, non-matching pairs; see also **S**Fig. 2), and then subtracted a baseline (distance >150 µm). *F, G*: Z-score for observing the matching (F, red) or non-matching (G, blue) pairs over distance: thin line, for each category combination from panel E; thick line, mean.

How does this stimulus-dependent re-tuning arise? One possibility is that it originates in the retina, with SC cells inheriting the retinal input properties. This is consistent with our observation that, in both RGC boutons and SC cells, the OS index generally increased as stimulus SF increased (**SFig. 1d,i**). Moreover, the probability of finding RGC bouton-SC cell pairs that showed similar DS/OS transition patterns between low and high SF stimulations decreased over distance on the surface of the SC, whereas that of opposite transition patterns increased instead (**Fig. 2e-g** and **SFig. 2**). This like-to-like spatial relationship supports a faithful transmission of the response characteristics from the retina to SC. This, however, does not exclude the contribution of local circuit interactions within the SC, giving rise to response preferences in SC cells that differ from those of the retinal inputs. Indeed, while the DS index of RGC boutons generally decreased with increasing SF, we found no significant change in the DS index for the SC cell population (**SFig. 1b,g**). These results suggest that both mechanisms are likely involved.

To further investigate the underlying mechanisms, we classified how the moving grating response changed from low to high SF conditions (**Fig. 3**). Specifically, focusing on those RGC boutons or SC cells that showed DS-to-OS transitions (e.g., **Fig. 3a,e**), we computed the normalized difference in their response vectors, and performed a clustering analysis (**Fig. 3b-h**; see Methods for details). In both populations, we identified two clusters. The first is a preferred-direction (PD) modulation group, where PD responses were most strongly affected. Specifically, as the stimulus SF increased, the PD responses decreased, while the rest remained largely intact (**Fig. 3b,c,f,g** *left*). This resulted in a DS-to-OS transition with a ∼90°-shift between the preferred direction under low SF stimulation and the preferred orientation under high SF stimulation (**Fig. 3d,h** *left*). In contrast, the second is a null-direction (ND) modulation group, where ND responses increased as the stimulus SF increased, while the responses to the other motion directions remained largely unaffected (**Fig. 3b,c,f,g** *right*). This led to a DS-to-OS transition without changes in the preferred direction and orientation (**Fig. 3d,h** *right*). These two clusters, however, showed distinct density bias (**Fig. 3b,f**): about four-to-five ratio between PD and ND modulation in RGC boutons (n=273 versus n=333), whereas approximately two-to-one ratio in SC cells (n=127 versus n=65; p<0.001, chi-square test). Moreover, RGC bouton - SC cell pairs of the same modulation type showed a stronger spatial dependence than those of distinct modulation types (**SFig. 3**). These results support that SC cells do not only faithfully transmit retinal inputs, but also dynamically transforms visual representations.

**Figure 3:**
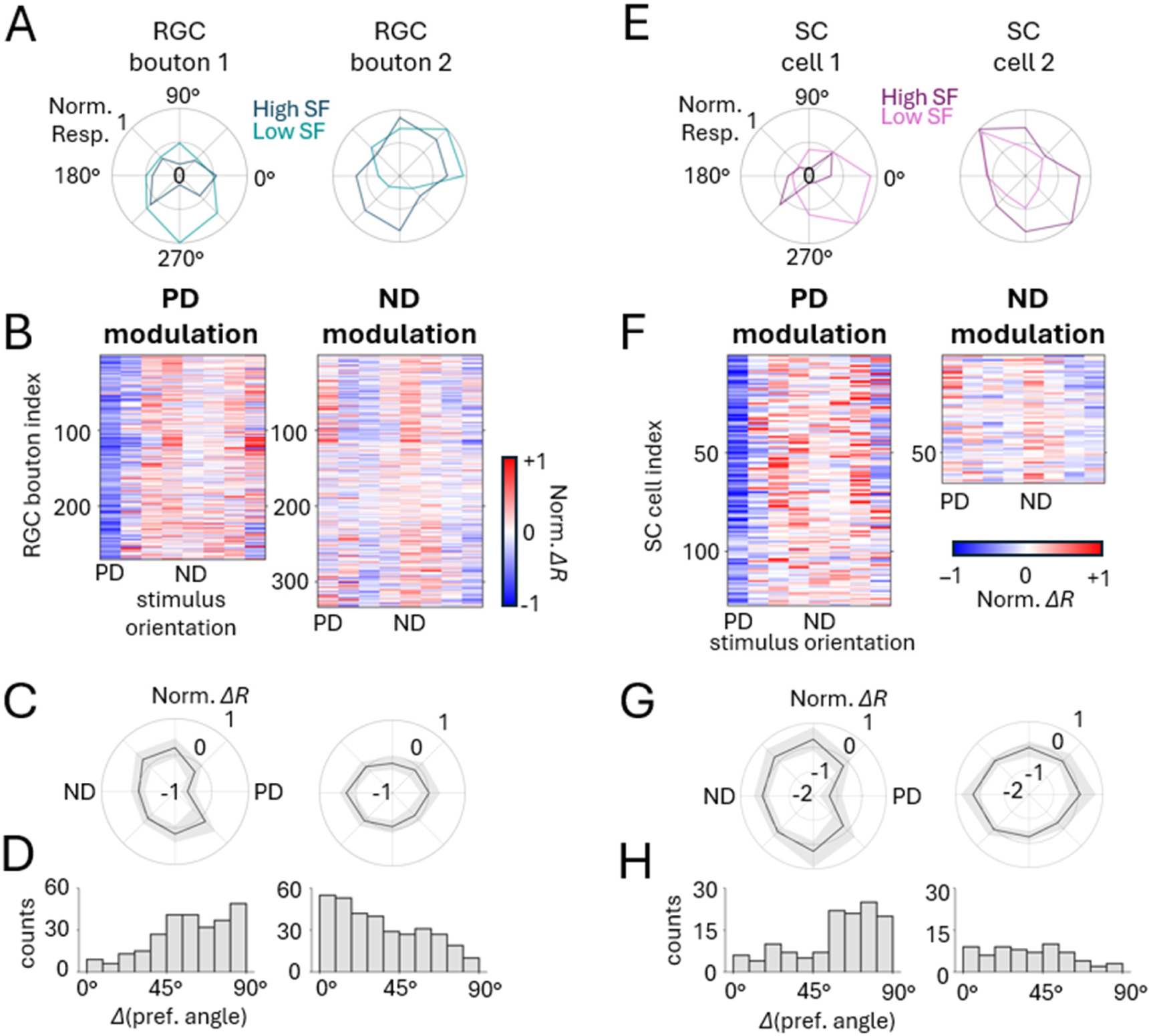
Two forms of stimulus-dependent re-tuning between orientation- and direction-selectivity exist for both retinal ganglion cell boutons and superior colliculus neurons. *A*: Representative directional response profiles of retinal ganglion cell (RGC) boutons to low- (light blue) and high- (dark blue) spatial-frequency (SF) drifting gratings presented in eight motion directions. Increasing SF primarily suppressed the response to the preferred direction (PD, 270°) in bouton 1, whereas it enhanced the response to the null direction (ND, 225°) in bouton 2. *B*: Clustering of normalized response differences (Norm. ΔR) between low- and high-SF stimulation for RGC boutons exhibiting DS-to-OS transitions. Each row of the heatmaps represents a single bouton, and each column corresponds to one of eight motion directions. Response difference vectors were circularly shifted to align each bouton’s PD under low-SF stimulation to the first column, placing its ND in the fifth column. Left, PD modulation group (n = 270); right, ND modulation group (n = 333). *C*: Median (line) and the first and third quartiles (gray shade) of the normalized response differences for each cluster. *D*: Histogram of the preferred angle differences between low and high SF stimuli for each cluster. *E-H*: Corresponding figure panels for superior colliculus (SC) cells: E, Representative SC cell responses with PD (left) and ND (right) modulations; F, clustering result (PD modulation, n=127; ND modulation, n=65); G, the normalized response differences for each cluster; H, histogram of the preferred angle differences for each cluster.

Our results thus far indicate that retinal feature representations undergo stimulus-dependent transformations during retinocollicular processing. We next investigated how different feature-selective signals are spatially organized across the retinocollicular pathway. Previous studies have suggested distinct spatial organizations of DS and OS signals in RGC boutons and SC cells (Feinberg and Meister, 2015; Ahmadlou and Heimel, 2015; Inayat et al., 2015; Cang et al., 2018; de Malmazet et al., 2024). Our simultaneous recordings allowed us to directly compare these organizations at retinal input and collicular output levels under identical stimulus conditions. Specifically, we examined how the similarity in DS or OS tuning varied with distance among RGC boutons at the input level, between RGC boutons and SC cells during retinocollicular transmission, and among SC cells at the output level (**Fig. 4** and **SFig. 4**). To quantify the tuning similarity, for each SF condition, we calculated the angular difference in preferred direction or orientation for each pair of DS or OS responses, respectively (*Δ*θ; e.g., **Fig. 4a,d**). We then determined the probability density distributions of these angular differences over distance, and normalized them by subtracting the chance-level distributions obtained by randomly shuffling preferred directions or orientations within the same data sets (e.g., **Fig. 4b,e**; see Methods for details).

**Figure 4:**
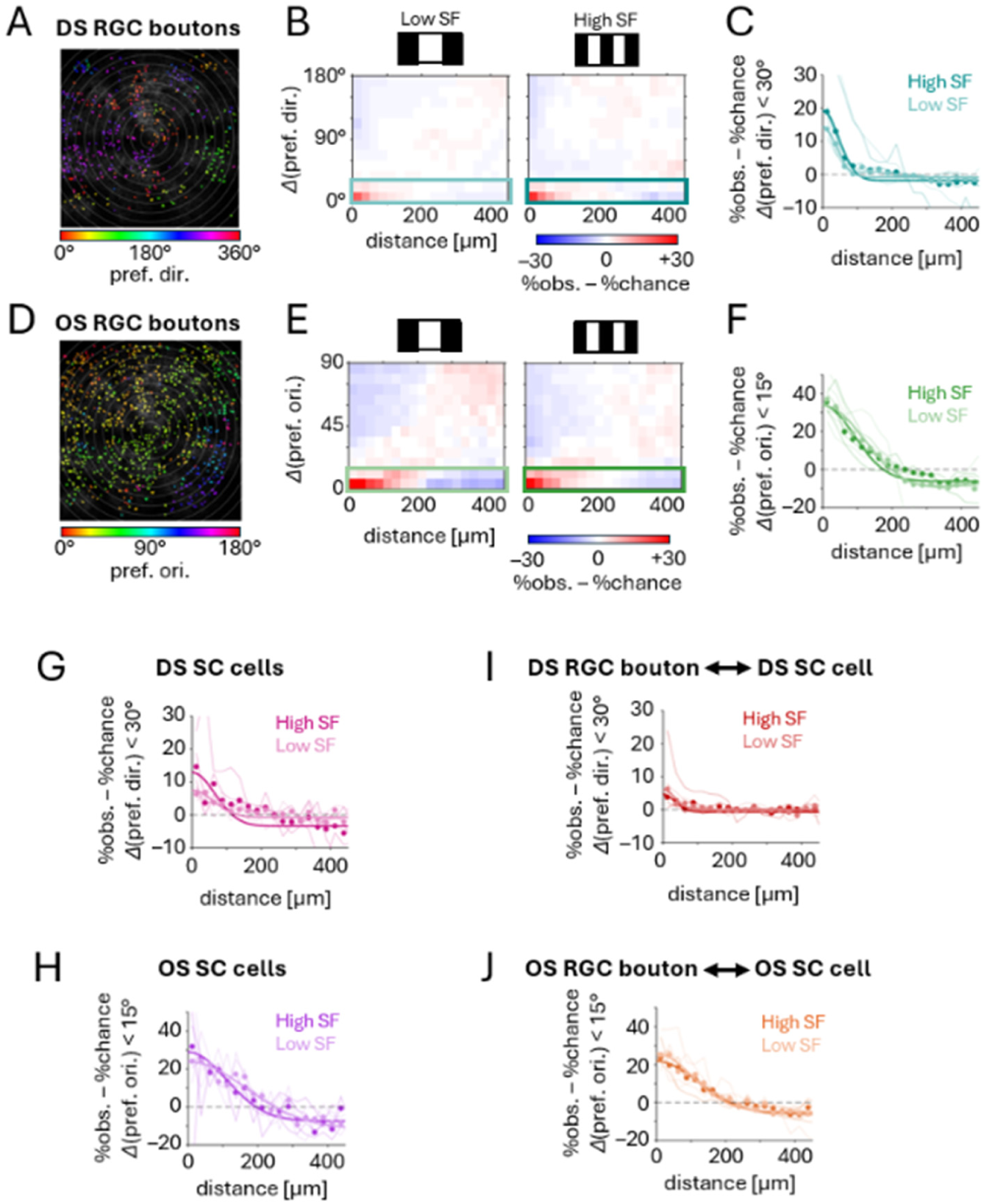
Functional connectivity between retinal ganglion cell boutons and superior colliculus cells is spatially more confined for direction-selectivity than for orientation-selectivity. *A*: Representative spatial organization of direction-selective (DS) retinal ganglion cell (RGC) boutons, color-coded by their preferred directions. Concentric circles have an incremental radius increase by 25 µm. *B*: Observed probability density of DS RGC bouton pairs, normalized by the chance level, across different angular differences of their preferred directions (*Δ*θ; 15° bin) over distance (25 µm bin) at low (left) and high (right) stimulus-frequency (SF) conditions. *C*: Normalized probability density of DS RGC bouton pairs with similar preferred directions (*Δ*θ<30°; see bounding boxes in B) as a function of distance; light blue, low SF condition; dark blue, high SF condition; thin lines, data from individual animal; dots, median; thick line, difference-of-Gaussians curve fit. *D-F*: corresponding data for orientation selective (OS) RGC boutons: D, representative spatial organization; E, normalized probability density of the bouton pairs across preferred-orientation differences over distance (left, low SF; right, high SF); F, normalized probability density of the pairs with similar preferred orientations (*Δ*θ<15°; see bounding boxes in E) over distance. *G,H*: Normalized density of superior colliculus (SC) cell pairs with similar preferred directions (G) or orientations (H) over distance. *I,J*: Normalized density of RGC bouton - SC cell pairs with similar preferred directions (I) or orientations (J) over distance.

At the retinal input level, we found that nearby RGC boutons exhibited more similar tuning preferences than expected by chance across stimulus conditions (**Fig. 4b,e**). This co-tuning bias was strongest at short distances and gradually diminished with increasing distance, approaching chance levels beyond ∼100 μm for DS and ∼200 μm for OS boutons. At longer distances (∼200-400 μm), OS boutons exhibited a more pronounced negative co-tuning bias, suggesting a broader, spatially antagonistic organization of OS tuning preferences, in contrast to the predominantly local co-tuning observed for DS boutons. To quantify the strength and spatial extent of co-tuning, we fitted a difference-of-Gaussians model to the chance-normalized probability density of similarly tuned pairs (DS, *Δ*θ<30°; OS, *Δ*θ<15°) as a function of distance. For DS RGC boutons, the model revealed a peak co-tuning bias of ∼15% (low SF, 14±3%; high SF, 19±4 %; 95% confidence interval), with a characteristic spatial scale of ∼60 µm (low SF, σ = 56±12 µm; high SF, σ = 66±17 µm; **Fig. 4c**). In contrast, OS RGC boutons showed a stronger peak co-tuning bias of ∼30% (low SF, 34±8%; high SF, 34±7 %) and a broader spatial scale of ∼150 µm (low SF, σ = 172±22 µm; high SF, σ = 128±27 µm; **Fig. 4f**). Together, these findings suggest that DS bouton clustering is largely confined to the spatial extent of individual RGC axonal arbors (∼100 µm; Hong et al., 2011), leading to a patchy DS map (Inayat et al., 2015; Chen et al., 2021), whereas OS bouton clustering extends over larger distances, forming a smoother OS map (Feinberg and Meister, 2015; de Malmazet et al., 2024).

At the SC output level, we observed a similar distinction between DS and OS tuning organization (**Fig. 4g,h** and **SFig. 4a-d**). Co-tuning bias was substantially weaker and spatially more restricted among DS cells (low SF, peak: 7±4%, σ = 87±49 µm; high SF, peak: 14±10%, σ = 75±55 µm; **Fig. 4g** and **SFig. 4a,b**) than among OS cells (low SF, peak: 23±19%, σ = 249±103 µm; high SF, peak: 28±9%, σ = 163±45 µm; **Fig. 4g** and **SFig. 4a,b**), broadly mirroring the spatial organization observed at the retinal input level. Consistent with this, co-tuning bias between simultaneously recorded RGC boutons and SC cells showed comparable spatial scales of ∼50 µm for DS (low SF, σ = 45±20 µm; high SF, σ = 49±55 µm) and ∼150 µm for OS responses (low SF, σ = 147±29 µm; high SF, σ = 171±42 µm). However, the strength of co-tuning bias differed markedly between DS and OS bouton-cell pairs. DS pairs had only a weak peak co-tuning bias of ∼5% at short distances (low SF, 6±2 %; high SF, 5±5 %), with negligible bias at longer distances (low SF, 0.0±0.7 %; high SF, −0.7±1.6 %). In contrast, OS pairs showed a stronger peak co-tuning bias of ∼25% (low SF, 26±5 %; high SF, 22±6 %), with a substantial negative bias at longer distances (low SF, −5±4 %; high SF, −6±6 %).

Taken together, these findings reveal feature-specific differences in the spatial correspondence between retinal input and SC output tuning. The strong and spatially extended OS co-tuning suggests that the smooth OS map in SC may largely follow the spatial organization of retinal inputs. In contrast, the weaker and spatially more restricted DS co-tuning indicates that SC direction preferences are less strongly predicted by those of nearby RGC boutons. This distinction is consistent with a greater contribution of selective input integration and local computations to the spatial organization of DS representations in SC.

## Discussion

Understanding how sensory representations are inherited and transformed across successive processing stages is a fundamental question in sensory neuroscience. By simultaneously recording presynaptic retinal ganglion cell (RGC) boutons and postsynaptic neurons in the superior colliculus (SC) of awake mice, we investigated how direction and orientation selectivity are represented and transformed along the retinocollicular pathway. Our results reveal that visual feature selectivity depends strongly on stimulus spatial frequency (SF), with both RGC boutons and SC neurons exhibiting a shift from direction selectivity (DS) toward orientation selectivity (OS) as SF increases (**Fig. 1** and **SFig. 1**). This shift occurs at the level of individual boutons and neurons (**Fig. 2** and **SFig. 2**), indicating that feature selectivity is not a fixed property, but can be dynamically re-tuned according to stimulus conditions. Although similar transitions were observed at both processing stages, their underlying response modulations differed: null-direction (ND) enhancement was more prevalent in retinal inputs, whereas preferred-direction (PD) suppression predominated in SC neurons (**Fig. 3** and **SFig. 3**). Furthermore, spatial co-tuning analysis revealed stronger and more spatially extended correspondence between retinal inputs and SC outputs for OS than for DS signals (**Fig. 4** and **SFig. 4**). Together, these findings suggest that stimulus-dependent changes in feature selectivity are already present in retinal inputs and further reshaped during retinocollicular processing. This highlights the dynamic and feature-dependent nature of visual information transformation along the retinocollicular pathway.

Our central finding is that DS and OS are not invariant response properties, but dependent on stimulus conditions (**Fig. 1**). DS-to-OS transitions occurred more frequently than OS-to-DS transitions as SF increased (**Fig. 2** and **SFig. 2**), demonstrating systematic re-tuning at the individual unit level. The presence of similar transitions in both RGC boutons and SC cells suggests that these changes are at least partly inherited from the retina (Shi et al., 2017). This interpretation is supported by the spatial correspondence between RGC boutons and SC cells that exhibit similar tuning (**Fig. 4** and **SFig. 4**). However, while the DS index decreased significantly with increasing SF in RGC boutons, no significant population-level change was observed in SC cells (**SFig. 1**). This difference suggests that retinal signals undergo additional transformations at the collicular level.

The differences between retinal input and collicular output were further reflected in the response modulation properties underlying DS-to-OS transitions (**Fig. 3**). We identified two distinct modulation patterns in both populations: suppression of PD responses, which often shifts the preferred stimulus axis, and enhancement of ND responses, which reduces directional response asymmetry while preserving the preferred axis. The relative prevalence, however, differed between the two populations: ND enhancement was more common in RGC boutons, while PD suppression predominated in SC neurons. This demonstrates that similar changes in feature selectivity can arise from distinct modulations at successive stages, likely through selective convergence of retinal inputs with distinct tuning properties (Shi et al., 2017; Reinhard et al., 2019) and/or local circuit computation within the SC (Gale and Murphy, 2016). Although the underlying circuit mechanisms remain unclear, our findings suggest that the SC does not simply relay retinal visual representations, but also reshapes their stimulus dependence (Cang et al., 2018; Heymans et al., 2026).

Our spatial co-tuning analysis revealed complementary principles of retinocollicular organization (**Fig. 4** and **SFig. 4**). Previous studies have demonstrated spatially organized OS maps in the mouse SC (Feinberg and Meister, 2015), while the spatial organization of DS map has remained debated (Chen et al., 2021). More recently, de Malmazet et al. (2024) demonstrated that the spatial organization of OS properties largely agree between retinal inputs and SC cells, whereas that of DS properties do not. Consistent with this distinction, we found that DS responses exhibited relatively localized co-tuning at both retinal input and SC output levels, whereas OS responses showed stronger and spatially more extended organization. Simultaneous recordings allowed us to further demonstrate that OS tuning was strongly correlated between neighboring RGC boutons and SC neurons, whereas DS tuning exhibited substantially weaker and spatially more restricted correspondence. These findings suggest that the spatial organization of retinal inputs may contribute strongly to collicular OS representations, while DS representations may involve more selective retinal integration or local processing in SC. However, spatial co-tuning itself does not establish direct synaptic connectivity, and whether these organizational differences contribute to stimulus-dependent re-tuning remains unknown.

From an ethological perspective, such flexibility may allow the retinocollicular pathway to adjust its emphasis on different visual features according to the spatial structure of natural scenes (Gale and Murphy, 2014; Sabbah et al., 2017; Cang et al., 2018; Li, et al. 2023). Low SF components convey coarse spatial information and are prominent in large-scale visual motion, such as optic flow generated during self-motion (Sabbah et al., 2017). Under these conditions, directional information can be particularly important for estimating movement through the environment and detecting changes in the visual environment. The predominance of DS responses at low SFs may therefore favor the representation of broad motion signals relevant to navigation and visually evoked innate behaviors. In contrast, high SF components emphasize finer spatial features, including edges, textures, and contours that help distinguish objects from their surroundings. The shift toward OS representations at higher SFs may thus enhance the encoding of local spatial structure, potentially facilitating object detection and segmentation in visually complex environments. In this framework, stimulus-dependent re-tuning could provide a flexible means of adjusting the relative emphasis without requiring entirely separate neuronal populations for each feature.

More broadly, this flexibility may reflect a principle of sensory processing in which feature representations depend on the statistics of incoming visual information. Previous studies have shown that DS and OS signals can coexist within individual retinal circuits. For example, Hanson et al. (2023) demonstrated that OS glutamatergic inputs contribute to the responses of ON-OFF DS RGCs, illustrating how different visual features can be integrated within a common retinal pathway. Our findings extend this perspective by showing that the relative DS/OS representations can change with stimulus SF at both retinal input and SC output levels. One possibility is that such re-tuning serves as a form of stimulus-dependent filtering, allowing the pathway to emphasize visual features as most informative under certain environmental conditions. However, whether this flexibility improves encoding efficiency or behavioral performance remains an open question.

Several limitations should be considered. First, simultaneous recordings enabled direct comparison of RGC inputs and SC outputs, but did not establish synaptic connectivity between them. Consequently, the mechanisms underlying their different response modulations remain uncertain. Second, calcium indicators report neuronal activity indirectly, and DS/OS classifications depend on response indices and statistical criteria. Because temporal frequency also varied with SF at a given drift speed, their independent contributions to re-tuning remain to be established. Finally, our experiments used moving gratings rather than naturalistic stimuli and did not directly assess behavioral consequences. Future studies combining naturalistic visual stimulation, cell-type-specific circuit manipulations, and behavioral measurements will help clarify the mechanisms and functional significance of this re-tuning.

In summary, our findings demonstrate that visual feature selectivity is dynamically re-tuned along the retinocollicular pathway. Although this flexibility is already present in retinal inputs, distinct response modulations at the retinal and collicular levels suggest additional transformations within the SC. Together with feature-specific spatial organization, these findings highlight the SC as an active processor that dynamically integrates and reshapes retinal signals to construct flexible visual representations across different stimulus conditions.

## Materials and Methods

No statistical method was used to predetermine the sample size. The significance level was 0.05 in all analyses unless otherwise noted. All experiments were performed under the license 233/2017-PR and 220/2024-PR from the Italian Ministry of Health, following protocols approved by the Institutional Animal Care and Use Committee at European Molecular Biology Laboratory. All data analyses were done in Python and Matlab.

### Animals

Experiments were performed in female C57BL/6J mice (n = 2; Jackson Laboratory, stock #000664, RRID:IMSR_JAX:000664) and transgenic Cart-Tg1 Cre mice (n = 2; Jackson Laboratory, stock #009615, RRID:IMSR_JAX:009615). The Cart-Tg1 Cre line was used for labeling direction-selective retinal ganglion cells (RGCs). Animals were 6–8 weeks old at the time of the first surgery, and imaging was performed between 12 and 24 weeks of age. Mice were housed under standard conditions on a 12-h light/12-h dark cycle (ambient temperature, ∼21 °C; humidity, 45–60%) with food and water provided ad libitum. After surgery, animals operated on the same day were housed together.

### Intravitreal Viral Injections

Intravitreal injection of recombinant adeno-associated virus (AAV) was used to express genetically encoded calcium indicators in RGCs. For wild-type mice, AAV2 pseudotyped with a hybrid capsid of AAV1 and AAV2 that carries the hSyn-axon-GCaMP8f expression cassette (Broussard et al., 2018) was injected into the vitreous chamber of the eye. For Cart-Tg1 Cre mice, a Cre-dependent construct (AAV2/1::hSyn-FLEX-axon-jGCaMP8f) was used to restrict expression to Cre-expressing RGCs.

Mice were anesthetized (induction, 4% isoflurane in oxygen; maintenance, 1.8–2.0%) and kept on a heated plate (Supertech Physiological Temperature Controller) to prevent hypothermia. Both eyes were protected with saline drops or a viscous eye ointment (VitAPOS, Ursapharm). On the left eye, a small puncture was made in the scleral surface between the sclera and cornea using a sterile 28–30G needle. An injection pipette (∼50 μm tip diameter, 30–40° bevel), prefilled with virus solution (∼1.5×10^14^ vg/mL in phosphate-buffered saline with 0.001% Pluronic F68 and 0.001% FastGreen), was inserted ∼1 mm into the vitreous chamber. Pipettes were made from borosilicate glass capillaries (1B120F-3, WPI) using a pipette puller (DMZ, Zeitz) and a microgrinder (EG-45, Narishige). Once a stable seal was achieved, 1.2 μL of virus solution was delivered at 10 nL/s using a microinjection pump (Neurostar NanoW or WPI NanoLiter 2010), with mineral oil (Sigma, M5904) filling the displacement space of the stainless-steel plunger. After injection, the pipette was left in place for at least 5 min before being carefully withdrawn. The treated eye was covered with ointment, and mice were allowed to recover from anesthesia in a warm chamber before being returned to their home cage.

### Intracranial Viral Injections

One week after the intravitreal viral injections, mice underwent intracranial viral injections targeting the superior colliculus (SC) on the same day as cranial window implantation. We used AAV2/1::hSyn-NES-jRGECO1a (Dana et al., 2016) to express the genetically encoded calcium indicator under the pan-neuronal human synapsin (hSyn) promoter.

After creating a craniotomy over the right SC, a glass injection pipette (∼30 μm tip diameter; WPI 1B120F-3 borosilicate capillary pulled with Zeitz DMZ puller) prefilled with viral solution (∼5×10^12^ to ∼4×10^14^ vg/mL in phosphate-buffered saline) was carefully inserted through the dura. The pipette was positioned using stereotaxic coordinates relative to Bregma (around −4 mm AP, 0.5–0.7 mm ML) and advanced to a depth of ∼1.25 mm. Viral solution (0.4–0.6 μL) was injected at 2 nL/s using a microinjection pump (Neurostar NanoW or WPI NanoLiter 2010). The pipette was left in place for at least 10 min after injection to allow diffusion, and then slowly withdrawn before continuing with cranial window implantation.

### Cranial Window Implantations

Cranial windows were implanted immediately after the intracranial injections (Molotkov et al., 2023). Window assemblies were pre-constructed by fusing a circular glass coverslip (diameter, 5 mm; thickness, 0.13–0.15 mm; Assistant Karl Hecht) and a cylindrical silicone plug (diameter, 1.5 mm; height, 0.75–1.0 mm; Kwik-Sil, WPI). The glass surface was treated with a corona treater (BD-20ACV, Electro-Technic Products) and cured by baking at 70-80 °C for 24 hours.

For surgery, mice were anesthetized with isoflurane (induction, 4% in O₂; maintenance, 1.5-2.0%) and secured in a stereotaxic frame (Stoelting 51625). Body temperature was maintained at 37 °C with a feedback-controlled heating plate (Supertech Physiological Temperature Controller), and eyes were protected with ophthalmic ointment (VitA-POS, Ursapharm). After disinfecting the scalp (Betadine 10%) and removing skin over the skull, the bone surface was lightly scored to improve cement adhesion. A craniotomy (approximately 3.0 mm AP, 2.5 mm ML) was performed over the right SC using a high-speed drill (OmniDrill35, WPI) with a 0.4 mm carbide ball-tip bur (Meisinger). Bleeding was controlled with hemostatic sponges (Cutanplast, Mascia Brunelli) soaked in sterile cortex buffer (125 mM NaCl, 5 mM KCl, 10 mM Glucose, 10 mM HEPES, 2 mM CaCl_2_, 2 mM MgSO_4_, pH 7.4). The cranial window was then positioned to gently displace the transverse sinus and posterior cortex anteriorly by ∼0.5 mm, centering the silicone plug over the medial-caudal SC. The implant was secured using tissue adhesive (Vetbond, 3M), and a custom titanium head-plate (0.8 mm thick) was cemented to the skull with acrylic cement (Paladur, Kulzer) mixed with cyanoacrylate glue (Loctite 401, Henkel).

Following the surgery, mice were allowed to recover in a heated chamber before returning to their home cages. Postoperative care consisted of daily intraperitoneal injections of carprofen (Rimadyl, 5 mg/kg) and enrofloxacin (Baytril, 5 mg/kg) for 3-5 days. Imaging experiments commenced 10-15 days later, after complete recovery of the cranial window.

### Visual Stimulation

Visual stimuli were presented using QDSpy 0.77beta software via a gamma-corrected digital light processing device (1280-by-720 pixels; 60 Hz) projected onto a spherical screen (radius, 20 cm) positioned approximately 20 cm from the contralateral eye, covering ±22° in elevation and ±36.5° in azimuth (Molotkov et al., 2023). To generate binary masks for calcium signal extraction, random water-wave patterns were presented for 2-10 minutes. For receptive field mapping, black-and-white random checkerboard patterns (rectangular fields 3.7°-by-2.9°, modulated independently at 4 Hz) were displayed for 10 minutes. Moving square-wave gratings of 3° or 20° spatial frequency at speeds of 7.5°/s or 15°/s were presented in eight different directions. Full-field sinusoidal stimuli were also used, including a 1.5 Hz sinusoid with linearly increasing contrast from 0% to 100% over 10 s (10 trials) and sinusoidal flickers at multiple temporal frequencies (1.875, 3.75, 7.5 Hz for 2 s; 15 Hz for 1 s; 10 trials). These full-field stimuli were preceded by an ‘OFF–ON–OFF’ sequence (2 s each) and interleaved with a 1-s gray screen. When no stimulus was presented, the screen remained uniformly gray to maintain a constant mean luminance (15.6 mW/m^2^ at the eye position).

### In vivo Two Photon Calcium Imaging

Prior to imaging, animals were habituated to remain head-fixed on a custom-made rotating platform (8-10 sessions across one week, ∼2 hours each). During imaging sessions, head-fixed animals were maintained on the platform for <2 hours per session (2-5 sessions per animal). Two-photon calcium imaging was performed using a galvo-resonant multiphoton microscope (Scientifica HyperScope with SciScan 1.3 software) equipped with a mode-locked tunable laser (InSight DS+, Spectra-Physics) and a CFI75 LWD 16X W plan fluorite objective (Nikon). Single-plane time-lapse images (1024-by-1024 pixels, 16-bit depth; frame rate, 15.4 Hz) were acquired at a field of view of approximately 0.65-by-0.65 mm and a depth of 120 μm from the SC surface. Fluorophores (GCaMP, green channel; jRGECO1a, red channel) were simultaneously excited at 1,000 nm (average power under the objective, 40-80 mW) to enable dual-color two-photon imaging. Emitted light was spectrally separated with a filter cube comprised of a dichroic beam-splitter (FF580-FDi01, Semrock) and bandpass filters (green channel, 525 ± 50 nm; red channel, 625 ± 90 nm), and detected with non-descanned GaAsP photomultiplier tubes (Hamamatsu).

### Calcium Image Analysis

We used Suite2p for image segmentation. For RGC bouton recordings (green channel), image masks were generated with Cellpose using the mean enhanced image from Suite2p (model, “cyto”; diameter, 2 pixels), and manually curated to select region-of-interests (ROIs) with an appropriate size and shape. Due to low image resolution, the ROI segments identified by Suite2p may represent clusters of RGC boutons, rather than individual synaptic boutons. Nevertheless, for simplicity, here we refer to these segments as boutons unless otherwise stated. Segmentation of SC cell bodies (red channel) was similarly done in Suite2p, first by extracting ROIs (diameter, 6 pixels) from the mean enhanced fluorescence image, followed by automated mask detection with Cellpose (model, “cyto”) and manual curation.

For each ROI segment, we normalized the fluorescent signal by subtracting the surrounding neuropil signal scaled by 0.9, and calculated ΔF/F relative to a rolling 20th percentile baseline (∼10 s), followed by 4-frame moving average smoothing to reduce high-frequency noise. To select visually responsive units, we then computed a response quality index: *RQI* = var[⟨*C*⟩_r_]_t_⁄⟨var[*C*]_t_⟩_r_, where *C* is the *T*× *R* response matrix (time samples in columns; trial numbers in rows), and ⟨·⟩_x_ and var[·]_x_ denote the mean and variance across the indicated dimension *x*, respectively. The RQI quantifies how strong and consistent the responses are across trials, and equals to 1 if the responses are identical across all trials. Here we focused on ROIs with *RQI* > 0.2, and used deconvolved spike trains from Suite2p for subsequent analyses.

### Direction- and Orientation-Selectivity Analysis

The direction- and orientation-selectivity indices were calculated from a normalized vector sum of the responses *R*_θ_ across all motion directions *θ* (in radian): *DSI* = ||∑_θ_ *e*^iθ^*R*_θ_⁄∑_θ_ *R*_θ_|| and *OSI* = || ∑_θ_ *e*^2iθ^*R*_θ_⁄∑_θ_ *R*_θ_ ||, respectively. The preferred angle was defined as the angle of the normalized vector sum. Statistical significance was assessed by randomly shuffling the responses across directions and trials (1,000 permutations) to generate a null distribution of DSI and OSI, respectively. We classified SC neurons and RGC boutons as direction-selective (DS) if *DSI* > 0.12 with the corresponding p-value below 0.05; orientation-selective (OS) if *OSI* > 0.12 with the corresponding p-value below 0.05 and not DS; and non-selective if they were neither DS nor OS. Data from all animals were pooled for each of the four spatiotemporal stimulus conditions—low special frequency (SF; 0.05 cycles per degree) at two temporal frequencies (0.38 or 0.77 Hz), and high SF (0.32 cycles per degree) at 2.51 and 5.02 Hz— and analyzed separately for RGC boutons and SC neurons (**Fig. 1**).

### Stimulus-Dependent Tuning Analysis

To investigate how DS/OS tuning properties depend on the stimulus conditions, we examined the response characteristics of RGC boutons and SC neurons in two ways. Firstly, to assess the relative dominance of direction or orientation tuning in low and high SF conditions, respectively, we calculated the DS/OS bias index, defined as (*DSI* — *OSI*)/(*DSI* + *OSI*). Random shuffling methods were used to compute the associated p-value, and each ROI was classified as DS-dominant (bias index > 0 with p < 0.05), OS-dominant (bias index < 0 with p < 0.05), or non-selective (p ≥ 0.05) accordingly (**Fig. 2**). The angle shift was calculated between the preferred direction in the DS-dominant condition and the preferred orientation in the OS-dominant condition.

Secondly, to investigate the underlying mechanisms of the tuning change, we performed an unsupervised clustering on the normalized response vectors for those ROIs that showed a change in the DS- and OS-dominance properties between low and high SF conditions. Specifically, we calculated Δ***R*** = ***R***^LSF^ — ***R***^HSF^, where *R^x^ = [R^x^_ω_, R^x^_ω+π/4_,…,R^x^_ω+7π/4_]/mean_θ_[R^x^_θ_]* is the normalized response vector for the stimulus condition *x*; and *ω* is the preferred direction under the DS-dominant condition. We then ran a K-means clustering to this set of Δ***R*** (**Fig. 3**).

### Spatial Organization Analysis

To investigate the spatial organization of the DS/OS properties, we performed pairwise analyses on all simultaneously recorded pairs of DS/OS RGC boutons and SC neurons (**Fig. 4**). Here we analyzed the DS and OS properties independently, where we chose the stimulus condition that maximized the DSI or OSI for each bouton/cell, respectively. To model the relationship between the distance and tuning alignment, we first calculated the Euclidean distance between the ROI centroids for each pair, and considered that their tuning properties were co-aligned if the angular tuning difference was less than 30° or 15° in DS or OS properties, respectively. For each animal, we then computed the co-tuning bias in each distance bin (25 µm radial bin size), defined as the percentage of the observed co-aligned pairs, subtracted by that in a shuffled dataset generated by randomly permuting the preferred direction/orientation over 1,000 iterations. We took the median of the co-tuning bias across all animals, and fitted a difference-of-Gaussians function to estimate the peak co-tuning bias and the characteristic spatial scale (*σ*_1_). The 95% confidence interval and a two-tailed p-value were calculated by random bootstrap methods (1,000 iterations).

## Author contributions

F.Z. and H.A. designed the study; F.Z. performed the experiments; F.Z. and H.A. analyzed the data; S.R. and H.A. supervised the study; F.Z., S.R. and H.A. wrote the manuscript.

## Acknowledgements

This work was supported by research grants from EMBL (H.A.). The EMBL Light Imaging Facility is acknowledged for support in histological image acquisition; EMBL IT Support for provision of computer and data storage servers; and the LAR facility for taking care of animals. We thank all the Asari and Rompani lab members for useful discussions, and in particular, Dmitry Molotkov for experimental support and Tristan Wiessalla for data analysis.

---

**Supplementary Figure 1:**
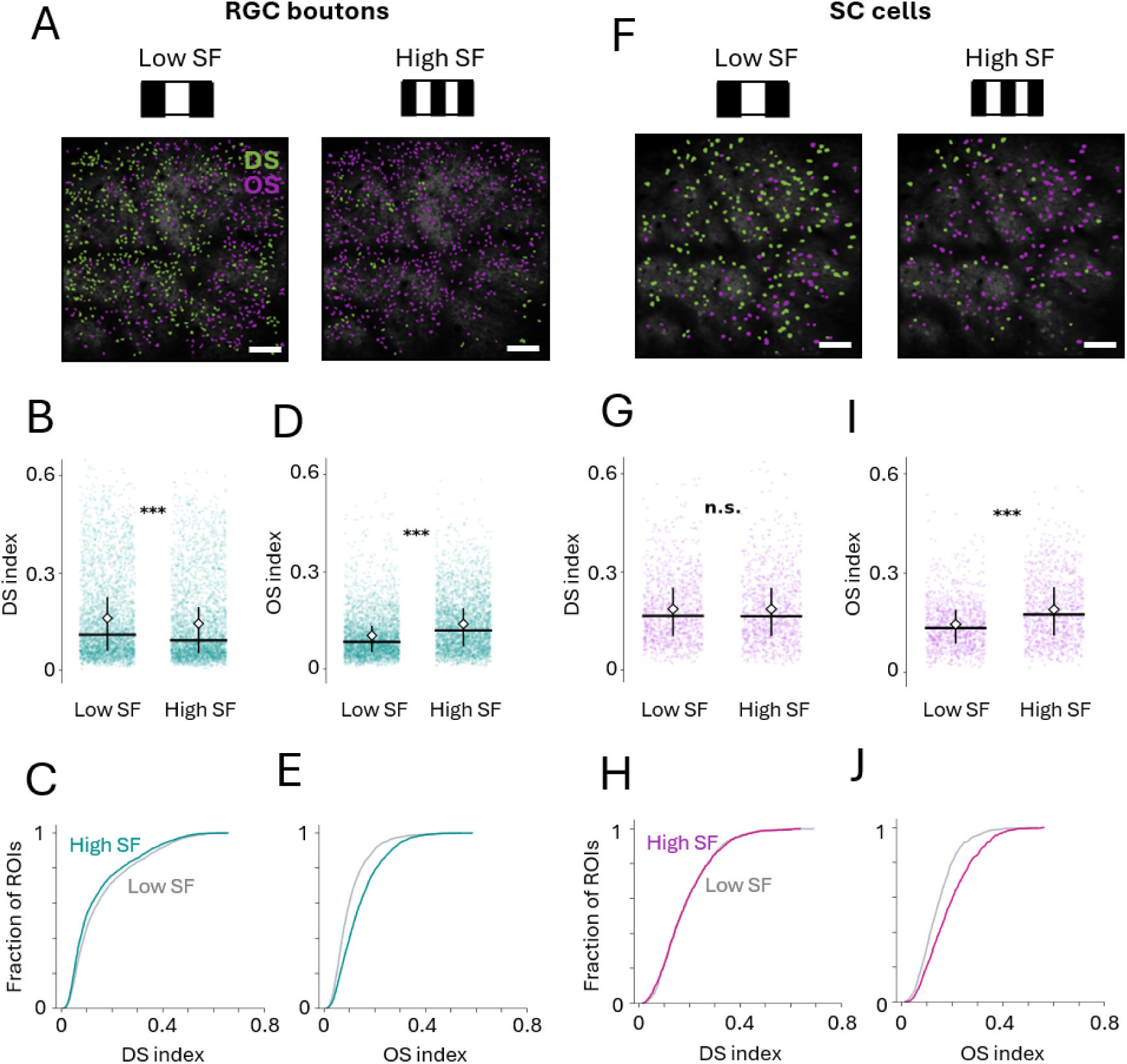
Direction- and orientation-selectivity of retinal ganglion cell boutons and superior collicular cells depends on spatial frequencies of visual stimuli. *A*: Representative spatial arrangement of direction-selective (DS, green) and orientation-selective (OS, violet) retinal ganglion cell (RGC) boutons, measured with low (left) and high (right) spatial frequency (SF) moving grating stimuli. Scale bar, 100 µm. *B,C*: Comparison of DS index of RGC boutons, measured with low and high SF stimuli (B, distribution, Wilcoxon signed-rank test; C, cumulative probability, KS-test): ***, p<0.001. *D,E*: Comparison of OS index of RGC boutons, measured with low and high SF stimuli as in panels B and C. *F–J*: Corresponding figure panels for superior colliculus (SC) cells: F, representative spatial arrangement of DS/OS units under low or high SF conditions; G, DS index distributions; H, cumulative probability of DS index; I, OS index distributions; J, cumulative probability of OS index.

**Supplementary Figure 2:**
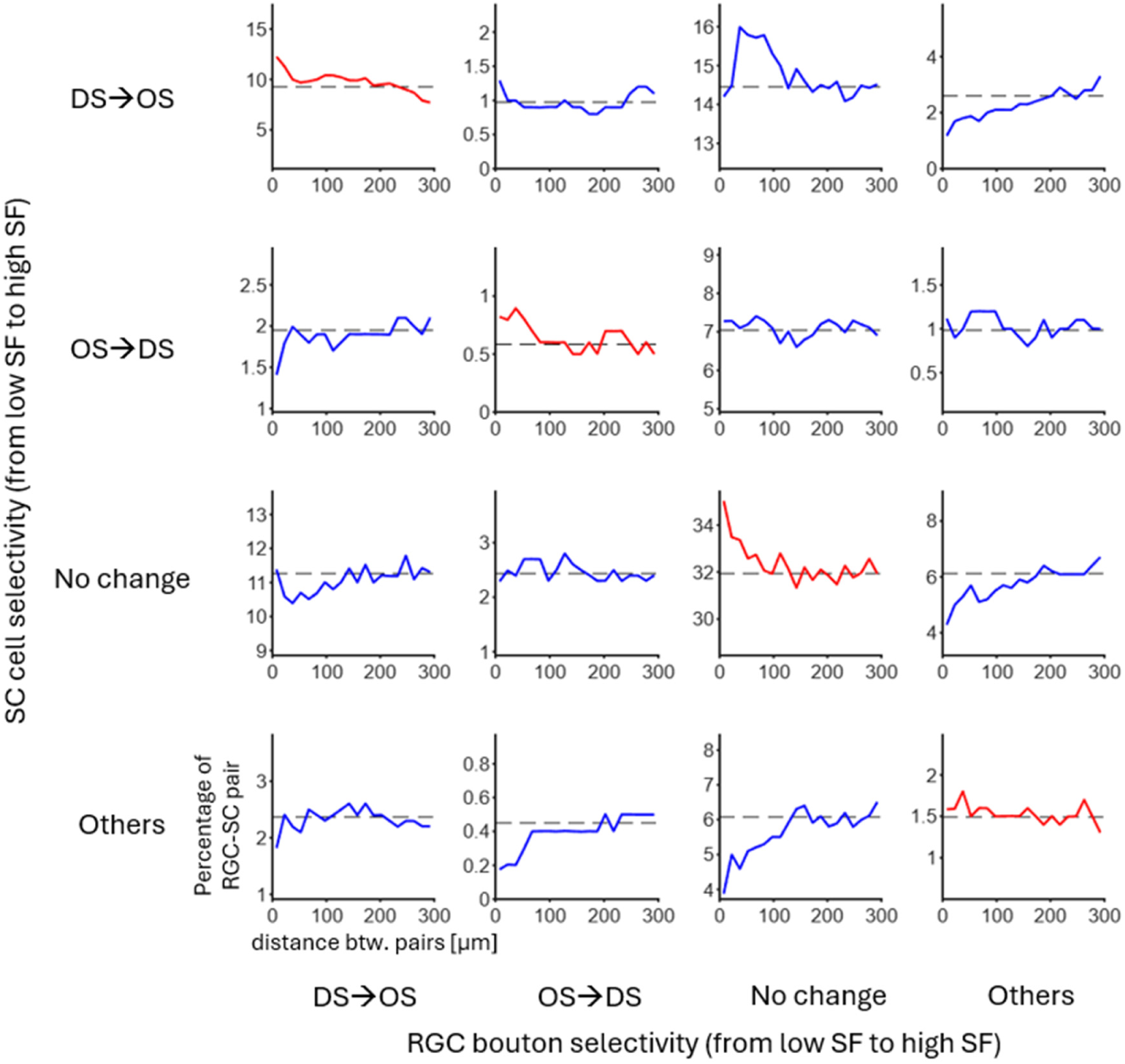
Retinal ganglion cell bouton – superior colliculus cell pairs with similar response properties were found more frequently at shorter distances, whereas those with dissimilar response properties at longer distances. We categorized how response selectivity of retinal ganglion cell (RGC) boutons and superior colliculus (SC) cells changed as stimulus spatial frequency increased (DS-to-OS, OS-to-DS, no change, and the rest; see also Fig. 2a**-d**), and computed the joint probability of observing matching (red, panels in diagonal) and non-matching (blue, off-diagonal panels) response properties over distance (bin size, 15 µm): in columns, RGC type; in rows, SC type; dashed line, baseline for each data set (distance, >150 µm).

**Supplementary Figure 3:**
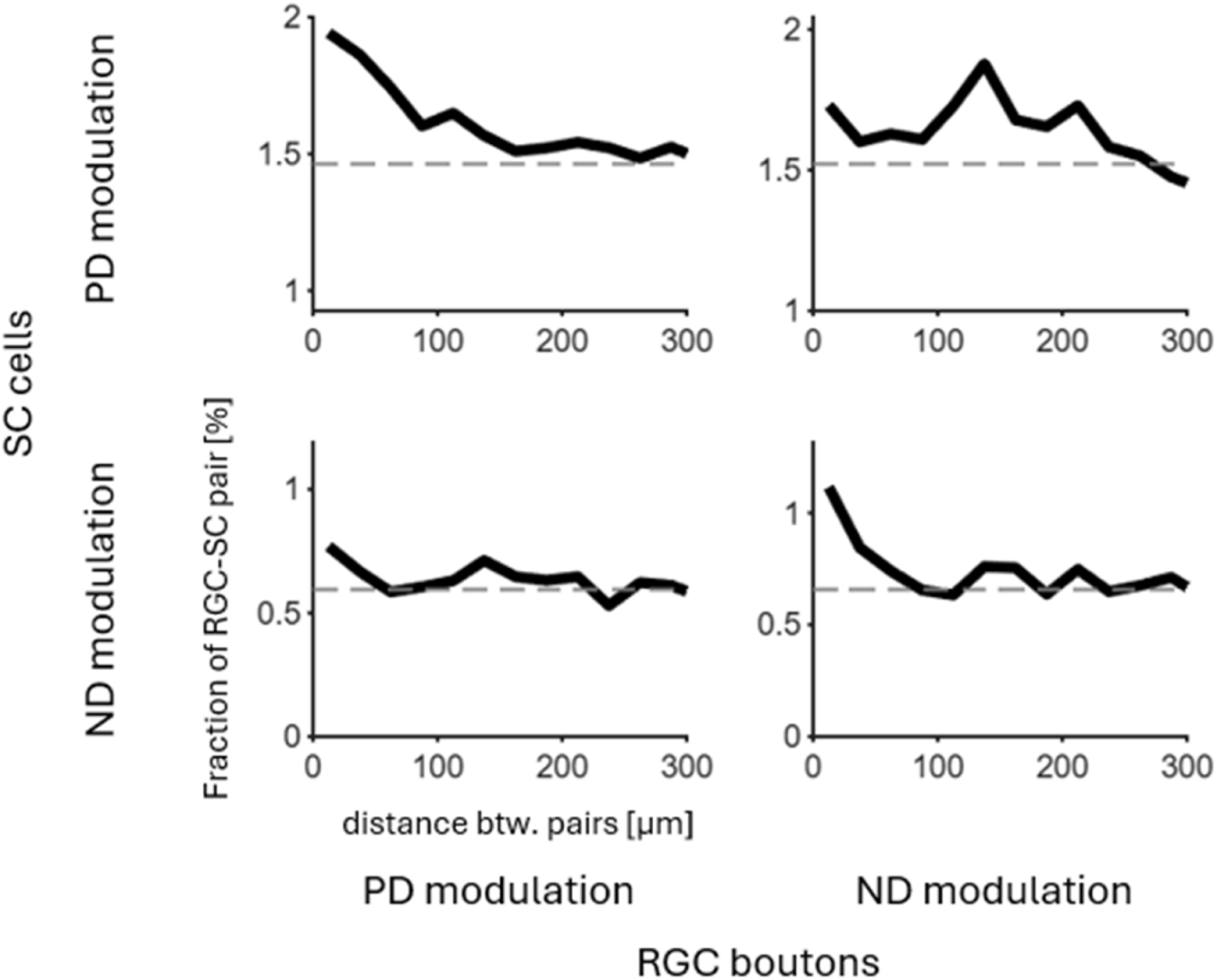
Similar forms of stimulus-dependent tuning were observed more frequently at a short distance between retinal ganglion cell boutons and superior colliculus cells. Fraction of retinal ganglion cell (RGC) bouton – superior colliculus (SC) cell pairs of different modulation types over distance (bin size, 30 µm): rows, preferred-direction (PD) and null-direction (ND) modulations for SC cells; columns, PD and ND modulation for RGC boutons. See Fig. 3 for clustering of the stimulus-dependent tuning properties.

**Supplementary Figure 4:**
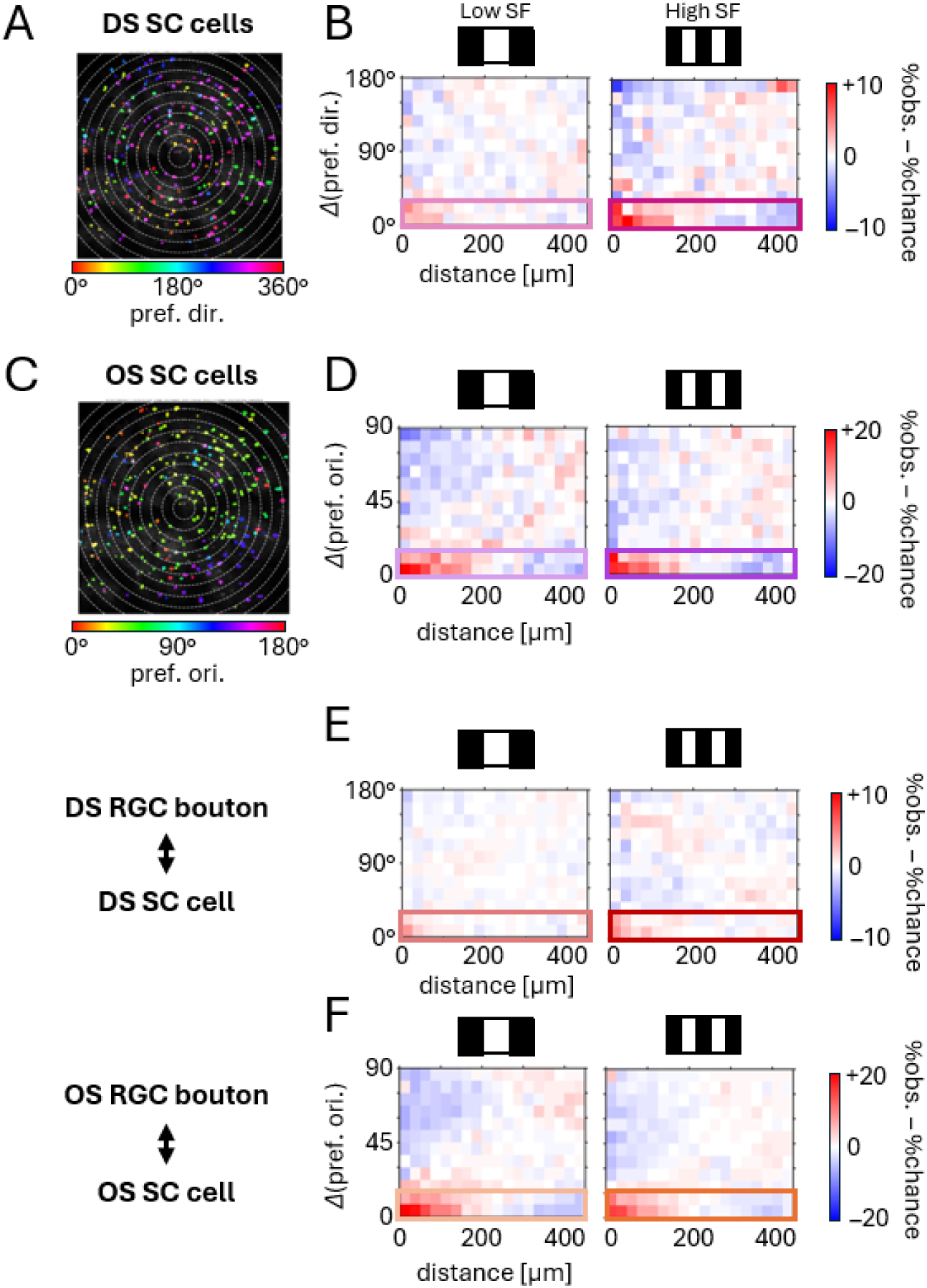
Spatial scales of superior colliculus cell pairs and retinal ganglion cell bouton - superior colliculus cell pairs across different preferred-orientation/-direction differences over distance. *A*: Representative spatial organization of direction-selective (DS) superior colliculus (SC) cells, color-coded by their preferred direction. Concentric circles have an incrementally increasing radius by 25 µm. *B*: Observed fraction of DS SC cell pairs, normalized by the chance level, across different angular differences of their preferred directions (15° bin) over distance (25 µm bin) at low (left) and high (right) stimulus-frequency (SF) conditions. Bounding box for Fig. 4G. *C,D*: Corresponding data for orientation-selective (OS) SC cells: C, representative spatial organization; D, normalized fraction of the cell pairs across different preferred-orientation differences over distance (left, low SF; right, high SF). Bounding box for Fig. 4H. *E*: Normalized fraction of the DS retinal ganglion cell (RGC) bouton - DS SC cell pairs across different preferred-direction differences over distance (left, low SF; right, high SF). Bounding box for Fig. 4I. *F*: Normalized fraction of the OS RGC bouton - OS SC cell pairs across different preferred-orientation differences over distance (left, low SF; right, high SF). Bounding box for Fig. 4J.

